# How much of the loss of phase locking is jitter? An exact decomposition and estimators for steady-state responses

**DOI:** 10.64898/2026.12.17.774837

**Authors:** Antonio Fernández Guerrero

## Abstract

The phase locking of steady-state responses across epochs is often read as a measure of the temporal precision of neural activity, but it falls both when the response jitters from epoch to epoch and when additive noise blurs its phase. We show that, for circular noise independent of the jitter, phase locking factorizes exactly into a jitter factor and a noise factor given in closed form by the Rice distribution, so that its loss splits into a jitter term and a noise term. From the complex Fourier coefficients of the epochs, which jitter spreads tangentially and noise isotropically, we derive three estimators with complementary weaknesses: an anisotropy index *L* with a calibrated null, a tangential estimator *T* that is robust to amplitude variability, and a difference estimator *D* that needs no noise reference. Contrast curves, simulated on a dataset’s real epochs, state how large a jitter the dataset can detect. Applied to the 40-Hz auditory steady-state response of 46 children and 69 adults, the method estimates the epoch-to-epoch jitter at about 1 ms (upper confidence limits 1.5–2.1 ms), whereas the design detects jitter reliably at group level only above 1.4–2.3 ms; at these signal-to-noise ratios almost all of the loss of phase locking is due to noise. Inverting phase locking with common approximations of the noise factor biases the jitter by as much as the jitter itself, and even the exact inversion reads amplitude variability as jitter. The method is implemented in the open-source Python package `ssrjitter`.

## 1 Introduction

Steady-state responses are the brain’s periodic responses to periodic stimulation (Picton et al., 2003), and their phase consistency across epochs, measured as the phase-locking value (PLV), the inter-trial coherence or its unbiased squared form, the pairwise phase consistency (Vinck et al., 2010), is one of their most used summaries. A lower phase consistency in a group or condition is often read as a loss of temporal precision: the response would arrive at a slightly different time in each epoch. This reading underlies, for example, the proposal of reduced temporal precision of neural activity in schizophrenia (Wolff et al., 2022) and the wider discussion of “neural unreliability” in clinical populations, where trial-to-trial variability, SNR and inter-trial coherence are measured side by side and do not always agree (Butler et al., 2017; Haigh et al., 2023; Brima et al., 2024).

Phase consistency, however, falls for two different reasons. Trial-to-trial jitter of the response shifts its phase from epoch to epoch; additive background noise, which is much larger than the response in single epochs of EEG, blurs the phase of every epoch even when the response itself is perfectly regular. Both shorten the mean phasor, and once the epoch coefficients are reduced to their phases they cannot be told apart. That noise lowers the PLV is well known, and Bharadwaj and Shinn-Cunningham (2014) showed by simulation that the measured PLV approaches the value set by the jitter only at high signal-to-noise ratio (SNR). What has been missing is an exact account of how the two mechanisms combine, and a way to estimate each from the data. Without it, a difference in phase locking between groups that also differ in SNR cannot be attributed to timing, and the inferred jitter is at best an upper bound.

The epoch coefficients carry more information than their phases. Their amplitude and phase together form a cloud in the complex plane, which has been used to detect steady-state responses (Victor and Mast, 1991) and, more recently, to describe their variability as an ellipse (Norouzpour et al., 2023). The geometry of this cloud differs between the two mechanisms: noise spreads it equally in all directions, whereas jitter spreads it along the arc of the mean response. This suggests that jitter can be estimated directly, provided that the reference for the noise is chosen with care (Mast and Victor, 1991).

Here we develop this idea into a method. We first show that, for any circular noise independent of the jitter, phase locking factorizes exactly into a jitter factor and a noise factor, the latter given in closed form by the Rice distribution (Rice, 1944), and we use the factorization to define *θ*, the fraction of the loss of phase locking that is due to jitter. We then derive three estimators of the jitter from the epoch coefficients, with complementary weaknesses: an anisotropy index *L*, a tangential estimator *T* that uses a noise reference, and a difference estimator *D* that needs none. Third, we introduce contrast curves, simulations built on the real epochs of a dataset, that state how large a jitter the dataset could have detected. Finally, we apply the method to the 40-Hz auditory steady-state response (Galambos et al., 1981; Picton et al., 2003) of children and adults, as a demonstration of what it can and cannot resolve at the SNR of typical recordings. The method is implemented in an open-source Python package, `ssrjitter`. This is a methods paper: it pools the clinical groups of the dataset and makes no claim about any of them.

## 2 Methods

### 2.1 Signal model

Consider a steady-state response at stimulation frequency *f*, cut into *K* epochs. For epoch *j* = 1, …, *K*, let *Z*_*j*_ ∈ ℂ be the Fourier coefficient at *f* . We model it as

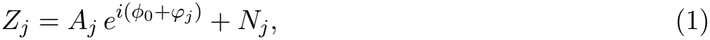

where *A*_*j*_ ≥ 0 is the response amplitude, *ϕ*_0_ the mean response phase, *φ*_*j*_ the phase jitter of epoch *j*, and *N*_*j*_ the additive background noise. We assume that:

1. the triplets (*A*_*j*_, *φ*_*j*_, *N*_*j*_) are independent and identically distributed across epochs;
2. *φ*_*j*_, *A*_*j*_ and *N*_*j*_ are mutually independent;
3. the noise is *circular* : 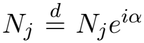 for every *α*, with E|*N*_*j*_|^2^ = N. In the Gaussian case, *N*_*j*_ ∼ *CN*(0, N), with variance N */*2 in each component.

Without loss of generality we set *ϕ*_0_ = 0 by rotating the complex plane. Unless stated otherwise, the amplitude is fixed, *A*_*j*_ ≡ *A*, and the per-epoch signal-to-noise ratio is *k* = *A*^2^*/ N* . A latency jitter *τ* maps onto a phase jitter *φ* = 2*πfτ*, so *σ*_*φ*_ = 2*πf σ*_*τ*_ ; at 40 Hz, 1 ms corresponds to 0.251 rad. The same latency jitter therefore costs (*f*_1_*/f*_2_)^2^ times more phase variance at *f*_1_ than at *f*_2_: 100 times more at 40 Hz than at 4 Hz.

#### Time scale of the jitter

In Eq. (1) the jitter *φ*_*j*_ is constant within an epoch: it is the variation of the response phase from one epoch to the next, at the time scale of the epoch length (1 s here). Jitter that changes faster, from cycle to cycle within an epoch, is averaged over the cycles of the epoch: it lowers the amplitude of the epoch coefficient and spreads response power into the neighbouring frequency bins, where it adds to the noise reference. The quantities estimated here therefore describe epoch-to-epoch jitter, not temporal precision at the scale of single cycles; how the estimates change with the epoch length is a direct test of the time scale.

### 2.2 Phase-locking measures

The phase-locking value is the length of the mean unit phasor, PLV = |E[*Z/*|*Z*|]|. Its plug-in estimator, 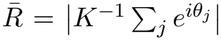 with *θ*_*j*_ = arg *Z*_*j*_, is biased upwards for finite *K*. The pairwise phase consistency (Vinck et al., 2010), the mean of cos(*θ*_*j*_ − *θ*_*l*_) over pairs *j*≠ *l*, satisfies exactly

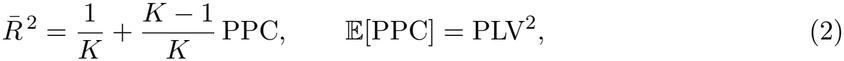

so the PPC is unbiased for PLV^2^ for any *K*. Nonlinear functions of the PPC, such as − ln PPC, are not unbiased (Jensen’s inequality); we return to this when estimating *θ*.

### 2.3 An exact factorization of phase locking

#### Noise alone

With *φ*≡0, the phase *ψ* = arg(*A* + *N*) of a fixed phasor plus circular Gaussian noise follows the Rice phase distribution (Rice, 1944).

**Proposition 1** (Phase locking of the Rice phase).

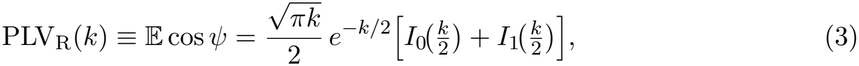

*where I*_0_ *and I*_1_ *are modified Bessel functions of the first kind*.

*Sketch*. In polar coordinates (*r, ψ*), the joint density of *A* + *N* is 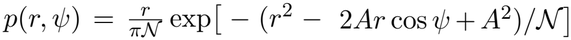. Conditional on *r*, the phase is von Mises with concentration *κ*(*r*) = 2*Ar/N*, so E[cos *ψ* | *r*] = *I*_1_(*κ*)*/I*_0_(*κ*). The marginal of *r* is the Rice density 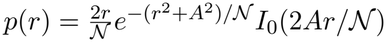. Hence 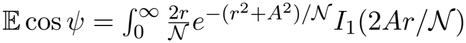 *dr*, an integral of the form 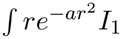 (*br*) *dr* that evaluates to (3). □

#### Jitter and noise together

**Proposition 2** (Factorization). *Under assumptions 1–3, with fixed amplitude*,

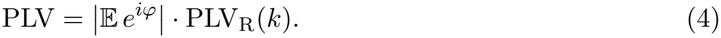

*Proof*. Write *Z* = *e*^*iφ*^ (*A* +*Ne*^*−iφ*^). Conditional on *φ*, 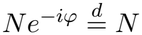 by circularity, so arg *Z* = *φ* +*ψ* with *ψ* independent of *φ* and Rice-distributed. Therefore E*e*^*i* arg *Z*^ = E*e*^*iφ*^ E*e*^*iψ*^, and E*e*^*iψ*^ = E cos *ψ* is real by symmetry. □

The proof uses only the circularity of the noise and its independence from the jitter. Gaussianity enters only through the explicit form (3): for any other circular noise the factorization holds with the corresponding second factor. The first factor is the characteristic function of the jitter evaluated at 1, so the factorization holds for *any* jitter distribution:

- wrapped normal with variance 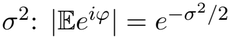
- von Mises with concentration *κ*: *I*_1_(*κ*)*/I*_0_(*κ*), the form used by Bharadwaj and Shinn-Cunningham (2014);
- uniform of width *w*: | sin(*w/*2)*/*(*w/*2)|, the form used by Wolff et al. (2022).

For a general distribution we define the circular jitter variance 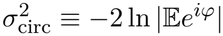 (Mardia and Jupp, 2000), which equals *σ*^2^ for the wrapped normal.

**Corollary 1** (The jitter fraction). *Taking logarithms of* (4) *squared*,

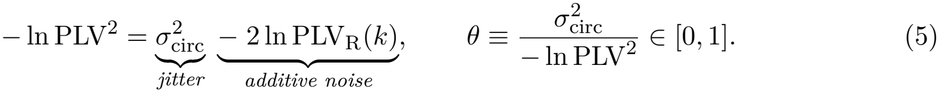

Thus *θ* is the exact fraction of the loss of phase locking, on a logarithmic scale, that is due to jitter, whatever the shape of the jitter distribution. The quantity 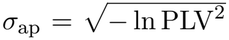, the jitter one would infer by ignoring the noise, is an upper bound on the true jitter and corresponds to *θ* = 1. Note that *θ* describes a recording, not only the response: for the same jitter, a recording with a lower SNR has a larger noise term and therefore a smaller *θ*. When two groups or conditions are compared, the relevant decomposition is that of the difference, 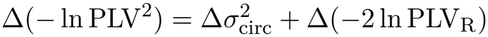, and the fraction of the difference that is due to jitter is 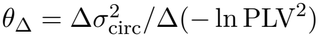, which need not lie between 0 and 1.

**Regimes of the noise factor**. Expanding (3),

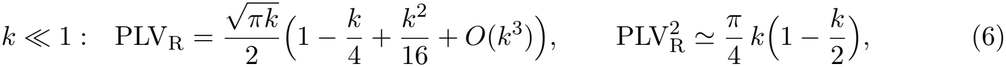

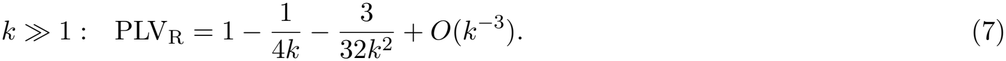

Two approximations in common use fail in the low-SNR regime typical of single-epoch EEG (Table 1). The Gaussian phase approximation *e*^*−*1*/*(4*k*)^ agrees with (3) to first order in 1*/k* but not to second, and breaks down for *k* ≲ 1 (at *k* = 0.25 it gives 0.37 instead of 0.42). The ratio form PLV^2^ ≈ *k/*(1 + *k*) has the right high-SNR limit but overestimates PLV^2^ by a factor 4*/π* as *k* → 0, so the SNR inverted from it is underestimated by up to 1 − *π/*4 ≈ 21%.

**Table 1:**
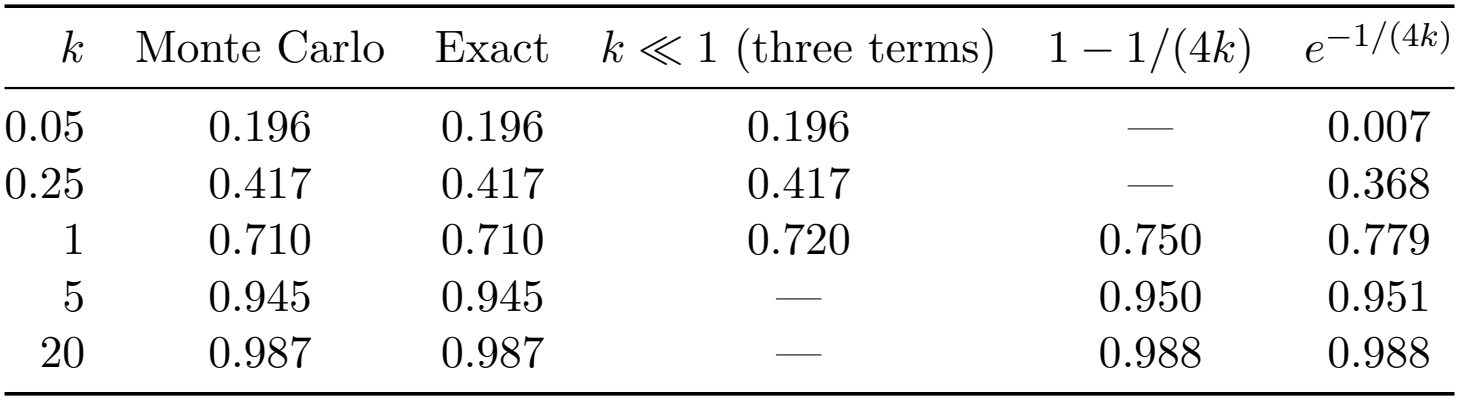
Phase-locking value (PLV) of a Rice vector with power signal-to-noise ratio *k*. Monte Carlo: 10^8^ epochs per row (NumPy SeedSequence 20261113, spawn key (79, 49)). Dashes: the approximation does not apply.

#### Variable amplitude

If *A* is random and independent of *φ* and *N*, conditioning on *A* gives

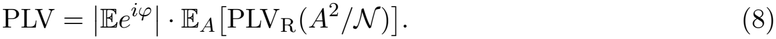

The factorization survives, and amplitude variability enters the noise factor, not the jitter factor: *θ* keeps its meaning. Because PLV_R_ is concave in *k* at low SNR, amplitude variability at a fixed mean power E[*A*^2^] lowers phase locking without any jitter; at a fixed mean amplitude the effect is small, because PLV_R_ is then nearly linear in *A*.

#### Signal-to-noise ratios add inversely

With fixed amplitude, the jitter splits the response power into a coherent part,, and a scattered 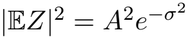,part, 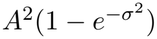 their ratio is 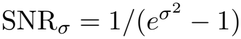. Adding the background noise to the scattered power,

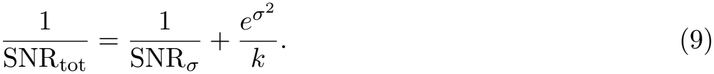

The jitter therefore matters only when SNR_*σ*_ is not much larger than 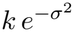.

### 2.4 Estimators of the jitter

The PPC alone cannot separate the two factors in (4). The epoch coefficients, however, carry more information than their phases. We rotate them to axes fixed to the mean response, *X*_*j*_ + *iY*_*j*_ = *Z*_*j*_ *e*^*−i* arg E*Z*^, so that *X* is the radial and *Y* the tangential component. With Gaussian jitter, fixed amplitude and circular noise,

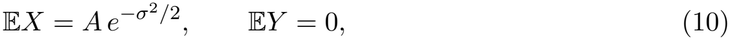

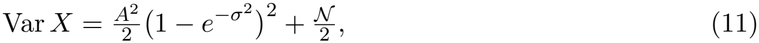

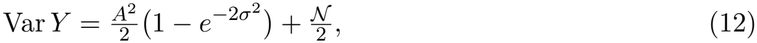

using 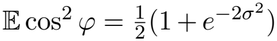 and 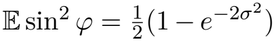. Noise spreads the cloud of coefficients equally in both directions; jitter spreads it tangentially, along the arc of the mean phasor; amplitude variability spreads it radially. This geometry underlies the three estimators.

#### The anisotropy index *L*

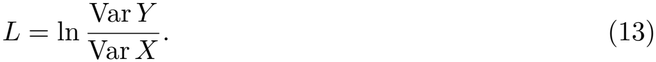

With noise alone, *L* = 0; jitter makes *L >* 0. Because the axes are fixed to the mean response, each axis corresponds to one mechanism, unlike ellipse descriptions with free axes (Norouzpour et al., 2023). *L* needs no noise reference, but its null distribution depends on *K* and on the SNR, and *L* measures the *net* anisotropy: amplitude variability adds radial variance and can hide jitter. In practice *L* is computed in four steps.

1. *Detection*. Only blocks with a detectable response enter, by Hotelling’s *T* ^2^ on the real and imaginary parts of the epoch coefficients (*α* = 0.01).
2. *Drift removal*. A slow drift of the response phase (for example, a residual clock mismatch between stimulation and recording) would also spread the cloud tangentially. We remove it by circular–linear regression of the epoch phase on epoch time, searching the drift on a grid from −300 to +300 ppm in steps of 2 ppm with parabolic refinement, and subtracting the fitted phase ramp.
3. *Null calibration*. We simulate null blocks (constant response plus circular Gaussian noise, no jitter) on a grid of *K* ∈ {74, 100, 125, 147, 170} and 12 values of PPC between 0.004 and 0.5, with 3000 blocks per cell, passed through the same detection and drift removal. (*K*−1) E[*L*] and ( *K* −1) Var[*L*] are fitted as cubic polynomials in ln PPC, and each observed block gets a corrected index *L*_*c*_ = *L* −E[*L* | *K*, PPC] and a null standard deviation 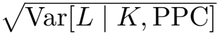.
4. *Conversion to σ*. The group statistic is the median of *L*_*c*_ over detected blocks. To express it as a jitter, we build the curve *L*(*σ*) by simulation with the real templates of the dataset (the epoch times, *K* and PPC of every block of the 40-Hz ascending condition): jitter is added while the noise is reduced so that each template keeps its PPC; *σ* runs from 0 to 1.2 rad in steps of 0.05, with 200 replicates per point. 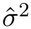 is obtained by interpolation on the increasing part of the curve, and by linear extrapolation (fitted on *σ* ≤ 0.3) below *L*(0), so that it is not truncated at zero.

Because a Gaussian null may understate the tails of real EEG, the observed group *L* is also compared with two nulls that keep the real magnitude of every epoch: the residuals of each block around its mean response are rotated by random angles (2000 rotations), either keeping the same persons or also resampling persons with replacement. The latter is the most conservative.

#### The tangential estimator *T*

With a noise reference 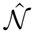, taken from the neighbouring frequency bins, the tangential variance gives

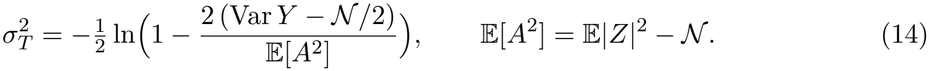

Since Var *Y* = E[*A*^2^] E sin^2^ *φ* +*N/*2 also when the amplitude varies, *T* is unaffected by amplitude variability. Its weakness is the noise reference: if the noise in the signal bin exceeds that of its neighbours by a factor 1 + *δ* (Mast and Victor, 1991), then, to first order,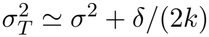.

#### The difference estimator *D*

From (11)–(12),

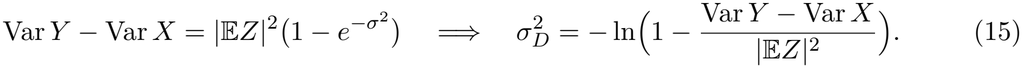

Any isotropic noise cancels in the difference, including an excess in the signal bin itself, so *D* needs no noise reference and answers the objection of Mast and Victor (1991) to neighbouring-bin references. Its weakness is complementary to that of *T* : with variable amplitude, 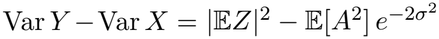, which is smaller than the fixed-amplitude value by Var 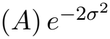, so 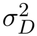 is biased downwards.

#### What *T* and *D* estimate

For a symmetric jitter distribution of any shape, with fixed amplitude, Var 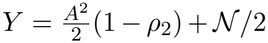 and 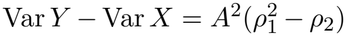, where *ρ*_*m*_ = E cos(*mφ*). Hence 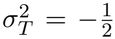 ln *ρ*_2_ and 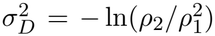, whereas the jitter factor and *θ* depend only on *ρ*_1_, through 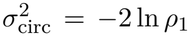 ln *ρ*_1_. The three coincide when 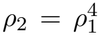, as for the wrapped normal distribution. For unimodal shapes the discrepancy is small (Section 2.7), but not for a mixture: if a fraction *p* of the epochs has a uniformly random phase (lapses), 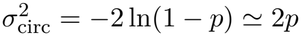, whereas 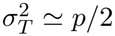 and 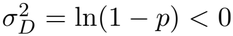. Phase lapses therefore produce a small positive *T* together with a negative *D*. Amplitude dropouts, in which the response is absent (*A* = 0) in a fraction *p* of the epochs, are a form of amplitude variability with 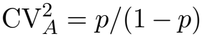: they give the same 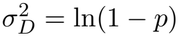 but leave *T* unchanged.

#### Diagnosing the mechanism

The radial and tangential excesses over the noise reference, *e*_*r*_ = Var *X/*( *N /*2) −1 and *e*_*t*_ = Var *Y/*( *N /*2) −1, separate the mechanisms: an isotropic excess *δ* falls on the diagonal *e*_*t*_ = *e*_*r*_; jitter raises *e*_*t*_; amplitude variability raises *e*_*r*_.

#### Group-level estimates and the jitter fraction

For each block we compute the moments 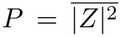, the unbiased *C* = (| ∑ _*j*_ *Z*_*j*_|^2^ − ∑ _*j*_ |*Z*_*j*_|^2^)*/*(*K*(*K* − 1)) for |E*Z*|^2^, and the sample variances *V*_*Y*_ and *V*_*X*_ (with *K* − 1 in the denominator) after rotating by the block’s mean phase; *N* is the mean power of the neighbouring bins. At group level, each person’s moments are divided by that person’s own *N* before averaging, and the formulas above are applied to the averages with *N* = 1. The resulting estimand is an SNR-weighted jitter,

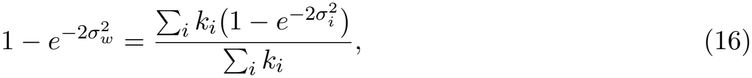

which reduces to *σ*^2^ when all persons share the same jitter. Because 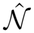 is estimated from 2*K* coefficients, normalizing by it inflates the normalized moments by a factor of about 2*K/*(2*K* − 1); with *K* ≈ 148 this biases 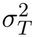 by about +0.004 rad^2^, which is included in all simulations (they use the same estimated reference) and is not corrected. Before *T* and *D* are computed, the drift of each block is removed with the same circular–linear regression as for *L*; without this step the estimates would be 0.01–0.04 rad^2^ larger. 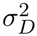 is computed in the same way from the averaged *V*_*Y*_ − *V*_*X*_ and *C*. The jitter fraction is 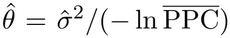, with the group-mean PPC of the same persons. We work throughout in *σ*^2^, signed and not truncated at zero; 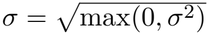 is reported only for presentation, and converted to time as *σ*_*τ*_ = *σ/*(2*πf*). Confidence intervals are percentile intervals (2.5 and 97.5) from a bootstrap over persons with 2000 resamples; differences between estimators or between blocks of the same persons use a paired bootstrap, and differences between populations an independent bootstrap in each.

#### “*L* to detect, *T* to measure”

*L* is a sensitive detector with a robust null, but its conversion to *σ* depends on the shape of the jitter distribution and on its heterogeneity across persons. *T* estimates a defined quantity, the SNR-weighted *σ*_*w*_. We therefore use *L* for detection (Section 2.5) and *T* for magnitude, and report *D* as a check that needs no noise reference.

#### Comparison with existing approaches

The usual way to read jitter from phase locking is to invert it: to take *σ*^2^ = −ln PPC, ignoring the noise, or to divide the PPC by an estimate of the noise factor first. We compared these inversions, with the noise factor given by the ratio approximation, the Gaussian approximation or the exact Rice expression at each person’s estimated SNR, against *T* and *D* in simulated groups with known jitter, with fixed and with variable amplitudes (Table 2). The anisotropy index *L* is not included because it is a detector whose conversion to *σ* depends on the templates of the dataset (Section 2.4).

**Table 2:** Estimates of the group jitter variance (rad^2^) by approaches that invert the phase locking and by the estimators of this paper; the true value is 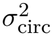, which equals *σ*^2^ except with lapses. Simulated groups of 60 persons, *K* = 148 epochs, wrapped-normal jitter, circular Gaussian noise, per-person SNR uniform in 0.1–0.5, noise reference from two neighbouring bins; 300 replicates. Entries: mean estimate (root-mean-square error). Inversions use the group-mean PPC and the mean noise factor at each person’s estimated SNR: none (“ignore noise”,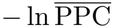), the ratio *k/*(1 + *k*), the Gaussian phase approximation *e*^*−*1*/*(2*k*)^, or the exact Rice factor PLV_R_(*k*)^2^. Amplitudes are fixed or gamma-distributed (CV_*A*_ = 0.4) with the same mean power; with phase lapses a fraction *p* of the epochs has a uniformly random phase; with a noise excess the noise power in the signal bin is 1 + *δ* times that of the neighbouring bins.

| Condition | True | Ignore noise | Ratio | Gaussian | Exact Rice | *T* | *D* |
|---|---|---|---|---|---|---|---|
| Fixed amplitude | 0 | 1.61 (1.61) | 0.10 (0.11) | −0.04 (0.09) | −0.01 (0.05) | 0.00 (0.03) | 0.00 (0.04) |
|  | 0.06 | 1.67 (1.61) | 0.16 (0.11) | 0.02 (0.09) | 0.06 (0.05) | 0.07 (0.03) | 0.06 (0.04) |
|  | 0.25 | 1.85 (1.61) | 0.35 (0.11) | 0.21 (0.08) | 0.24 (0.05) | 0.25 (0.04) | 0.24 (0.06) |
| CV<sub>*A*</sub> = 0.4 | 0 | 1.80 (1.80) | 0.28 (0.29) | 0.14 (0.16) | 0.18 (0.19) | 0.01 (0.03) | −0.14 (0.15) |
|  | 0.06 | 1.85 (1.79) | 0.34 (0.29) | 0.20 (0.16) | 0.24 (0.18) | 0.07 (0.03) | −0.08 (0.15) |
|  | 0.25 | 2.04 (1.79) | 0.53 (0.29) | 0.39 (0.16) | 0.43 (0.19) | 0.25 (0.04) | 0.10 (0.16) |
| Phase lapses, *p* = 0.10 | 0.21 | 1.82 (1.61) | 0.31 (0.11) | 0.17 (0.09) | 0.21 (0.05) | 0.06 (0.15) | −0.10 (0.32) |
| Noise excess *δ* = 0.05 | 0.06 | 1.71 (1.65) | 0.32 (0.26) | 0.25 (0.20) | 0.23 (0.17) | 0.14 (0.09) | 0.06 (0.04) |

### 2.5 Contrast curves

A null result is informative only if the design could have detected the effect. Butler et al. (2017) followed the same logic when they added temporal and amplitude jitter to observed evoked responses to quantify the sensitivity of their measures; contrast curves formalize it for steady-state responses, with the same calibrated test as the data. We therefore estimate, by simulation, the power of the group test on *L* to detect jitter in a given dataset. Each simulation uses the dataset’s real blocks as templates, described by their epoch times and their observed PPC. In each replicate:

1. *n* persons are drawn with replacement from the templates;
2. each block is simulated with the *K* and epoch times of its template, a unit response with jitter, and circular Gaussian noise whose power is set, through the exact Rice relation, to reproduce the template’s PPC;
3. the simulated blocks go through the same chain as the data: detection by *T*^2^, drift removal, *L* and its calibration.

The group test detects jitter when the group median of *L*_*c*_ exceeds the 95th percentile of its null distribution (simulated with *σ* = 0, 10 000 replicates). At the individual level, we report the fraction of persons with a detected block and *L*_*c*_ above 1.645 null standard deviations. Two families of curves are computed: power as a function of an added jitter *σ* (0 to 1.5 rad in steps of 0.1, with the template noise unchanged, so that the PPC falls), and power as a function of the jitter fraction *θ* at fixed PPC (0 to 1 in steps of 0.1), with 1000 replicates per point.

To check the Gaussian noise assumption, the curves are repeated with real noise: in each epoch, the noise is the coefficient of the same epoch in a neighbouring bin (*f*−4, *f*−3, *f* −2, *f*−1 or *f* + 2 Hz; at 4 Hz the bin at 0 Hz is replaced by *f* + 3), normalized to unit mean power within its block, rotated by a random angle, and scaled per person and block so that the simulated PPC without jitter reproduces the observed one. With *σ* = *θ* = 0, the false-positive rate of the group test was between 4.6% and 5.8% (mean 5.0%).

### 2.6 Empirical demonstration

#### Participants

We used the second series (series B) of an auditory steady-state EEG dataset recorded at the University of Málaga. The adult cohort comprised 69 participants (52 women and 17 men; age 23.8±5.7 years, range 19–46). The child cohort comprised 46 participants aged 7 to 12 years (17 girls and 29 boys; age 9.7 ± 1.8 years). Both cohorts included typical readers and readers with dyslexia (adults: 52 and 17; children: 29 and 17); this paper does not separate or compare them, and all analyses pool the two groups. Adult controls had no neurological condition and no reading problems. Adults with dyslexia had sought assessment because they suspected reading difficulties, and the diagnosis was confirmed by a member of the research group with a battery of reading tests administered online and in person. Children with developmental language disorder, ADHD without dyslexia, epilepsy, developmental delay, low IQ or autism were excluded; children with dyslexia were included with or without a co-occurring condition. Of 61 children in the dataset, 8 were excluded on these clinical criteria and 7 by the common age range of the two groups (7.0 to 13.0 years). In the adult cohort, two technical test sessions and one participant at the request of the research team were excluded before analysis, and one listed participant had no recording.

#### Stimuli and procedure

The stimuli were Gaussian white noise multiplied by a sinusoid at *f*_*m*_ = 2, 8 and 20 Hz. Because the product has no carrier, its envelope is |sin(2*πf*_*m*_*t*) |, with its fundamental at 2*f*_*m*_: the envelope modulation frequencies were 4, 16 and 40 Hz, as measured in the sound files. Each block lasted 150 s, without onset or offset ramps (16-bit WAV, 44.1 kHz, normalized to peak). The six blocks were presented in a fixed order, 4–16–40–40–16–4 Hz (an ascending and a descending series), with block onsets about 155 s apart. Sounds were delivered with E-Prime through consumer in-ear earphones (the same pair throughout) at a fixed nominal volume of the presentation computer; the level was not calibrated in dB SPL. During recording, participants watched silent cartoons on a tablet, with eyes open; the video was not synchronized with the sound. One trigger marked the onset of each block; there was no audio channel. The presentation computer and sound card were replaced during data collection, which defines two acquisition batches with different clock drifts (+6 and −42 ppm), corrected in the epoching.

#### Recording

EEG was recorded with an actiCHamp amplifier and active electrodes (Brain Products) from 31 scalp positions of the 10/20 system (Fp1, Fp2, F7, F3, Fz, F4, F8, FC5, FC1, FC2, FC6, T7, C3, Cz, C4, T8, CP5, CP1, CP2, CP6, TP10, P7, P3, Pz, P4, P8, PO9, O1, Oz, O2, PO10), with FCz as online reference, plus a bipolar vertical EOG above and below the right eye. The sampling rate was 500 Hz, with no high-pass filter, a 140-Hz hardware low-pass filter and no notch filter. The target impedance was below 10 kΩ; in the adults, the median measured impedance was 4.0 kΩ, although the target was not reached in every channel. Electrode positions were not digitized; we used template positions.

#### Preprocessing

Data were preprocessed with MNE-Python (Gramfort et al., 2013) in the following order. FCz was restored as a channel. Two filtered copies were made: one for analysis, with a 1-Hz high-pass filter (zero-phase FIR, 1-Hz transition band) and no low-pass or notch filter, and one for ICA fitting, band-passed at 1–100 Hz. Segments of 1.651 s around the start, the end and each recording interruption were discarded. Bad channels were detected by a robust amplitude criterion (5 median absolute deviations) and by excess 50-Hz line power, and interpolated with spherical splines. The data were re-referenced to the average of all channels except TP10, which carried a stimulus-locked artifact in part of the sessions. Extended Infomax ICA was fitted with as many components as the data rank, and components were labelled with ICLabel (Pion-Tonachini et al., 2019; Li et al., 2022). Only ocular components (probability ≥ 0.8) *without* a stimulus-locked response were removed; stimulus locking was tested by a circular-shift surrogate test (1000 surrogates, *α* = 0.01). After ICA, a channel exceeding 150 *µ*V peak-to-peak in more than 25% of the epochs was interpolated, and epochs exceeding 150 *µ*V peak-to-peak in the frontocentral region were rejected. The same pipeline was applied to children and adults.

#### Epochs and Fourier coefficients

Each block was cut into contiguous 1-s epochs, starting 2 s after the block trigger, on a grid fixed to the trigger and corrected for the clock drift of the batch (epoch *k* starts at (2 + *k*)*/*(1 + *ε*) s after the trigger), up to 148 epochs per block. Epoch onsets were rounded to the nearest sample, and the residual was undone in the frequency domain by multiplying each coefficient by *e*^*−i*2*πfδ*^, where *δ* is the rounding residual; without this correction, rounding alone rotates the phase by up to ±14^*°*^ at 40 Hz. The Fourier coefficient was *X* = (2*/N*) rfft(*x*) without a window, so that bin *b* falls at *b* Hz. The analysed signal is the mean complex coefficient of a frontocentral region of seven channels (Fz, FCz, FC1, FC2, Cz, C3 and C4, excluding bad channels). A fixed linear combination of channels preserves the circularity of the noise; it preserves the jitter as phase jitter only if the jitter is common to the generators that contribute to it, because independent jitter in generators with different phases appears in part as amplitude variability of their sum. Blocks with fewer than 74 accepted epochs were excluded. The median number of accepted epochs per block was 147–148 in both cohorts (range 91–148 in adults and 98–148 in children). The noise reference for *T* was the mean power of the bins at 39 and 41 Hz, with 38 and 42 Hz as a sensitivity check. Jitter was estimated at 40 Hz only; at 4 and 16 Hz we report phase locking and the contrast curves. The primary analysis uses the whole block, from 2 s after the trigger, with one epoch set throughout: epochs that follow a recording interruption are excluded (101 of 60 302 epochs in the adults, in two blocks; none in the children). A secondary analysis restricted to 30–150 s of each block is reported separately. That segment was chosen after an exploratory analysis had located the tangential excess there, so it is post hoc and its estimates may be inflated.

### 2.7 Robustness checks

We verified that the conclusions were not driven by the following, each in a dedicated analysis (Supplementary Table S1): the rounding of epoch onsets; a slow phase drift rather than epoch-to-epoch jitter (a drift would make the autocorrelation of the epoch phases positive); the use of the same 40-Hz sound file in both blocks; jitter in the time reference of the epochs; epochs following recording interruptions; the approximation of the SNR by a ratio instead of the exact Rice relation; leakage of the response into the neighbouring bins; a narrow spectral peak near the stimulation frequency; a non-Gaussian jitter distribution; the choice of neighbouring bins as noise reference (39/41 versus 38/42 Hz, and the reference-free estimator *D*); an excess of noise in the signal bin itself (Mast and Victor, 1991); the circularity of the noise; a mixture of jittered epochs and epochs with a random phase (lapses); and, as a check, a fixed spatial filter instead of the frontocentral average.

### 2.8 Software and code availability

Analyses used Python 3.14.7, MNE-Python 1.13.2, MNE-BIDS 0.19.0, MNE-ICALabel 0.10.0, NumPy 2.5.3, SciPy 1.18.1 and pandas 3.0.6. The estimators, their calibration and the contrast curves are implemented in `ssrjitter` (version 0.1.1, BSD-3-Clause licence), a stand-alone Python package that depends only on NumPy and SciPy. It includes 39 tests on simulated data, and gives identical results to the analysis code for all deterministic computations (the simulation-based calibration agrees within Monte Carlo error). Its examples reproduce the simulations in Tables 1, 2 and S1. The code is available at https://github.com/boxerito/ssrjitter and archived on Zenodo (doi:10.5281/zenodo.24782285, all versions; version 0.1.1, doi:10.5281/zenodo.25046969). The EEG recordings and all person-level derived values cannot be shared publicly, because most participants are minors. They may be made available by the Leeduca research group upon reasonable request, subject to approval by the Ethics Committee of the University of Málaga. The code and the simulated data needed to reproduce all simulation results are public.

## 3 Results

### 3.1 The factorization in simulation

Figure 1 shows why phase locking alone cannot separate the two mechanisms. Jitter and additive noise both shorten the mean phasor, and once the epoch coefficients are projected on the unit circle they leave the same trace. In the complex plane they do not: jitter spreads the cloud along the arc of the mean response, noise spreads it equally in all directions. At the SNR measured in our children (Fig. 1d), the PLV is almost entirely set by the noise factor.

**Figure 1.**
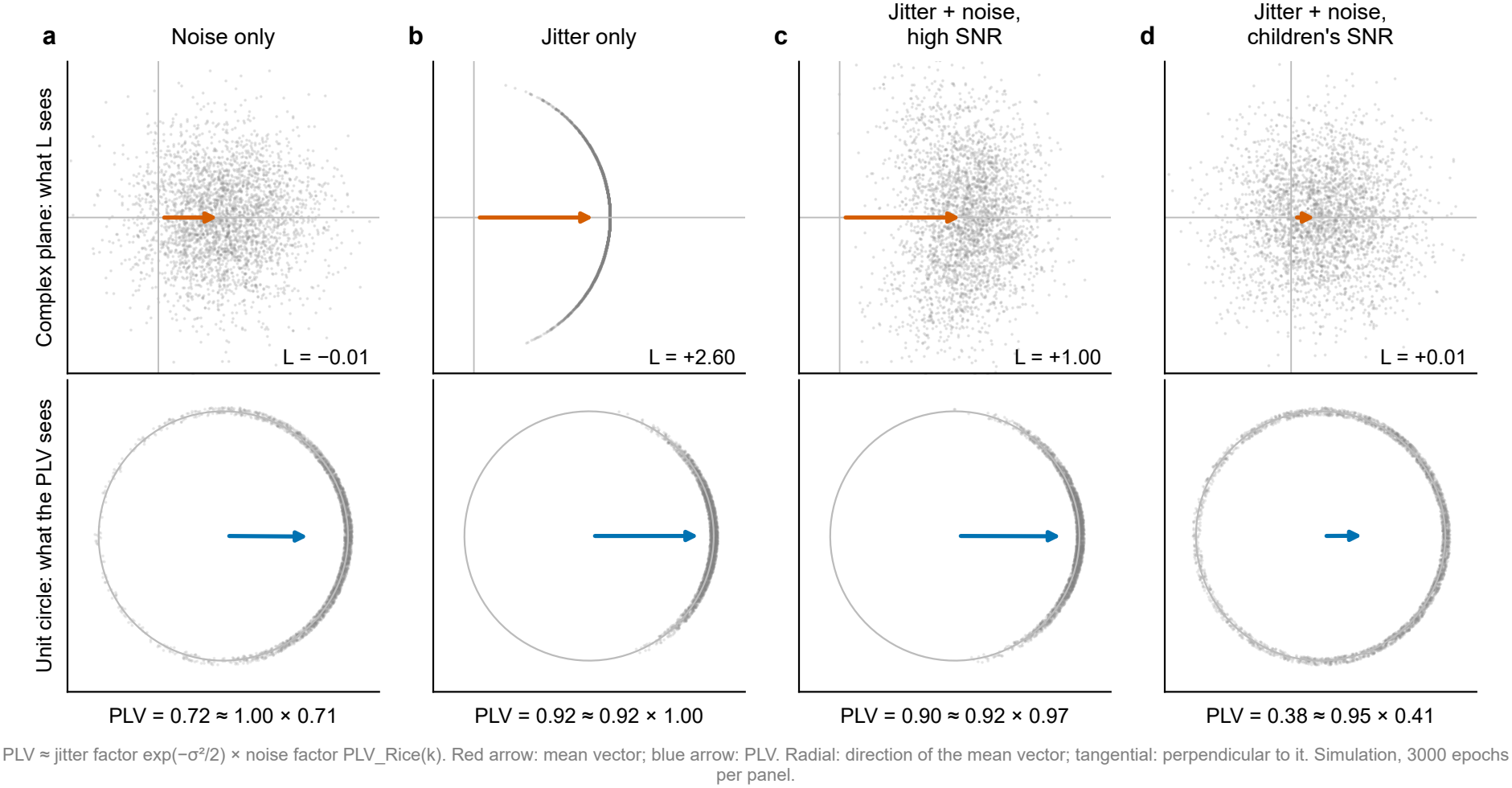
What *L* sees and what the PLV sees. Top: the epoch coefficients in the complex plane (red arrow, mean vector). Bottom: their projection on the unit circle, which is all the PLV uses (blue arrow). (a) Noise only. (b) Jitter only. (c) Jitter and noise at high SNR. (d) Jitter and noise at the SNR measured in the children, with the jitter measured in them (*σ* = 0.33 rad; whole block, ascending); here *L* (+0.01) is indistinguishable from that of noise alone (− 0.01). Jitter spreads the cloud tangentially and noise isotropically; on the circle the two mechanisms are indistinguishable, but in the plane they are not. The PLV of each panel is written as the product of its jitter factor and its Rice noise factor (Eq. 4). Simulation, 3000 epochs per panel.

The noise factor is far from 1 in this regime (Fig. 2a). The per-epoch SNR at 40 Hz, *k* = *A*^2^*/N*, was obtained from the group-mean PPC after discounting the jitter estimated by *T*, by solving 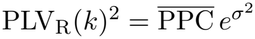 with the exact Rice relation; this is the same PPC used for *θ*. In the ascending block it was 0.23 [0.18; 0.30] in the children and 0.34 [0.28; 0.40] in the adults (39/41-Hz reference; 0.25 and 0.36 with the corrected 38/42-Hz reference), and in the descending block 0.22 and 0.29. For the typical responder, from the median PPC of the persons with a detectable response and assuming no jitter, it was 0.17 [0.14; 0.26] in the children and 0.34 [0.29; 0.42] in the adults (ascending block). At these values the Gaussian phase approximation *e*^*−*1*/*(4*k*)^ underestimates the noise factor substantially, and the ratio approximation misestimates the SNR: simulations calibrated with the ratio reproduced only 0.90–0.92 of the observed PPC, against 1.00 with the exact relation. On the plane of SNR and jitter, the measured points fall in the region where noise dominates, with *θ <* 0.1 (Fig. 2b).

**Figure 2.**
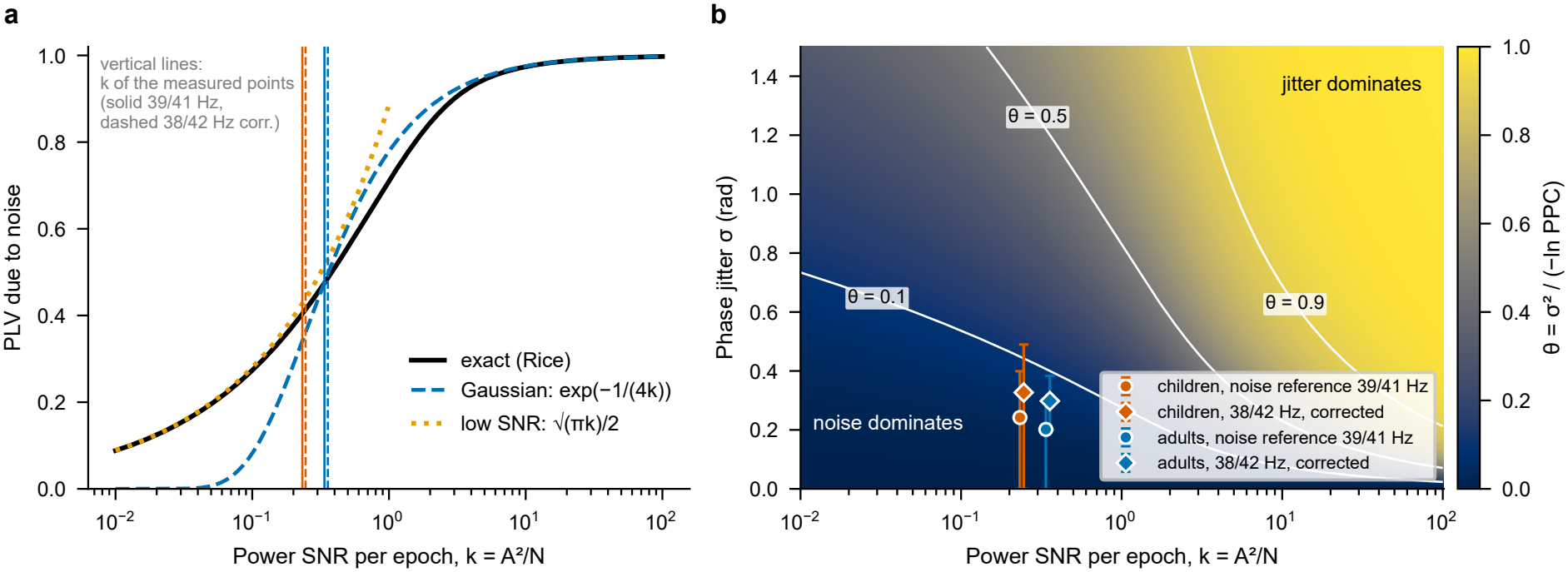
The factorization. (a) The noise factor PLV_R_(*k*): exact Rice expression (Eq. 3), Gaussian approximation *e*^*−*1*/*(4*k*)^ and the low-SNR limit 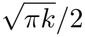, as a function of the per-epoch SNR; vertical lines mark the SNR of the measured data. (b) The jitter fraction *θ* on the plane of SNR and phase jitter, with the regimes in which noise or jitter dominates; markers are the jitter measured by estimator *T* in children and adults (40 Hz, ascending block, whole block), with 95% CIs, for two noise references.

### 3.2 Behaviour of the estimators

After calibration, the null of *L* was well controlled: 4.5% of 14 375 simulated null blocks exceeded 1.645 null standard deviations, for a nominal 5% (Fig. 3c).

**Figure 3.**
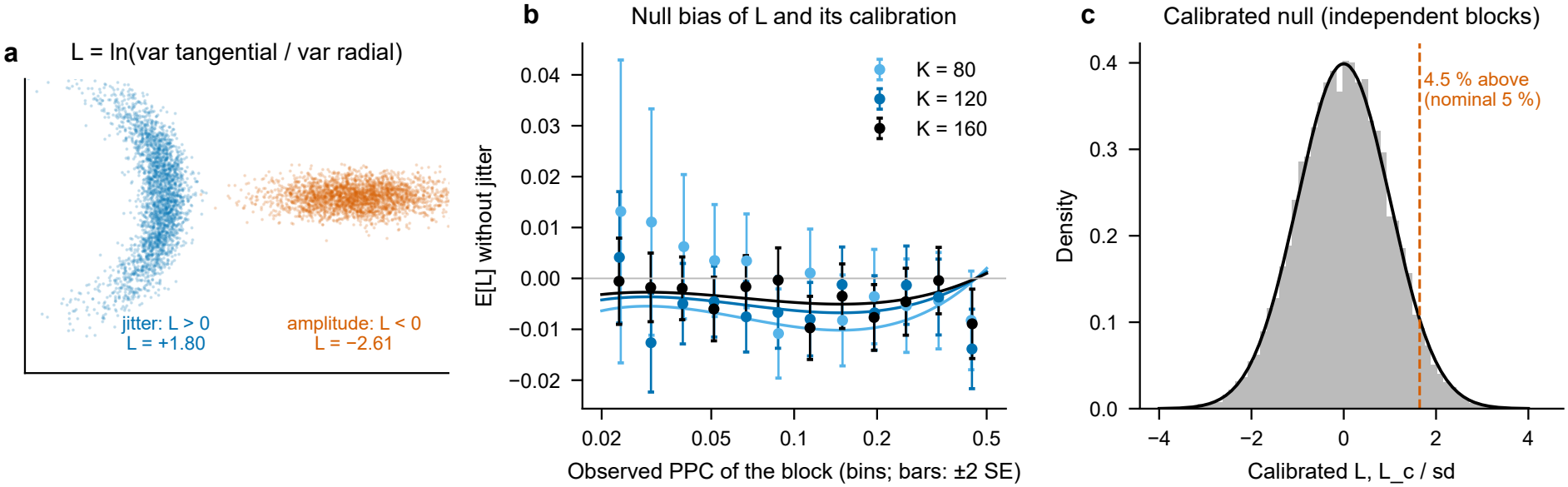
The anisotropy index *L*. (a) *L* as a quadrupole: jitter elongates the cloud tangentially (*L >* 0), amplitude variability radially (*L <* 0). (b) Bias of *L* without jitter as a function of the observed PPC of the block and of *K*, with its calibration (bars, ±2 SE). (c) Null distribution of the calibrated index in independent simulated blocks; the dashed line marks 1.645 null standard deviations.

The three estimators have complementary weaknesses (Fig. 4). With a true jitter of 0.5 rad (*σ*^2^ = 0.25), *T* returned *σ*^2^ = 0.252, 0.252 and 0.255 for an amplitude coefficient of variation of 0, 0.2 and 0.4, and recovered 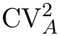 (0.003, 0.048 and 0.164 for true values 0, 0.04 and 0.16). *D* and *L*, by contrast, fell with amplitude variability, to *σ* ^2^ = 0.103 and 0.097 at CV_*A*_ = 0.4. In simulations built on the real templates of each cohort, an isotropic noise excess of 5% in the signal bin inflated *σ* by *T* by 20–26% (true *σ* = 0.35 rad) but left *D* unbiased (−5 to −8%); an amplitude variability of CV_*A*_ = 0.4 left *T* unbiased ( −2%) and drove *D* and *L* to zero. With non-Gaussian jitter of the same circular variance, the bias of *σ* by *T* stayed between −13% and +10%, whereas the conversion of *L* to *σ* ranged from −29% to +29%, depending on the shape. This is the basis of the rule “*L* to detect, *T* to measure”.

**Figure 4.**
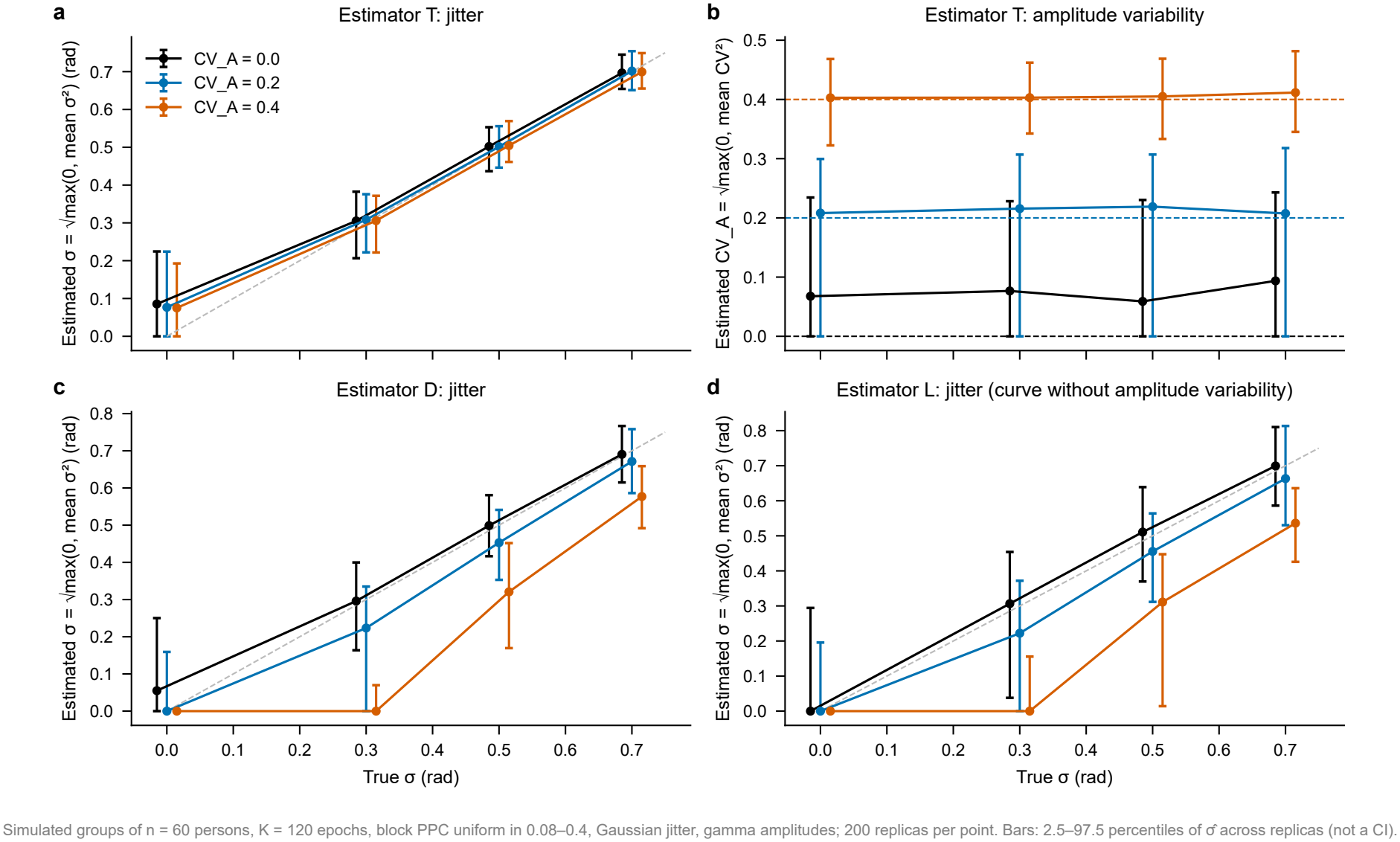
Behaviour of the estimators under amplitude variability. Simulated groups of 60 persons, *K* = 120 epochs, block PPC uniform in 0.08–0.4, Gaussian jitter and gamma-distributed amplitudes with coefficient of variation CV_*A*_ of 0, 0.2 and 0.4. (a) Estimator *T* recovers the true jitter whatever CV_*A*_. (b) *T* also estimates CV_*A*_. (c) Estimator *D* and (d) estimator *L* fall when the amplitude varies. Bars: 2.5–97.5 percentiles across 200 replicates.

### 3.3 Comparison with existing approaches

Ignoring the noise attributes the whole loss of phase locking to jitter and overestimates the jitter variance by about 1.6 rad^2^, more than six times the largest jitter simulated (Table 2). Correcting the phase locking for the noise factor helps only if the factor is exact: the ratio approximation leaves a bias of about +0.10 rad^2^ and the Gaussian approximation one of about −0.04, both of the order of the jitter we measured, whereas the exact Rice inversion is unbiased with fixed amplitudes. All inversions, however, read amplitude variability as jitter: with CV_*A*_ = 0.4 the exact inversion returns 0.18 rad^2^ for a response without any jitter. The bias arises because only the mean power of the response, not its mean amplitude, can be estimated, whereas at low SNR the noise factor depends on the mean amplitude (Eq. 4 and the paragraph on variable amplitude). *T* was unbiased in these six conditions and had the smallest error; *D* was unbiased with fixed amplitudes and biased downwards with variable amplitudes. The two conditions that violate the assumptions of *T* reverse the ranking. With phase lapses, the exact inversion recovers 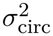, the quantity that defines *θ*, whereas *T* recovers about a quarter of it and *D* turns negative. With a 5% noise excess in the signal bin, *T* and all inversions are biased upwards, the inversions through the estimated SNR, and only *D* is unbiased. No estimator is best in every condition; their disagreement is what identifies the condition, which is why we report them together.

### 3.4 What the paradigm can detect

The contrast curves set the scale against which the empirical estimates must be read (Fig. 5). At 40 Hz, the group test on *L* reached a power of 0.8 only for added jitters between 0.57 and 1.11 rad (2.3–4.4 ms) in the children and between 0.35 and 1.41 rad (1.4–5.6 ms) in the adults (ascending block, Gaussian noise; with real noise, 2.6–4.2 ms and 1.4–5.5 ms). Power fell again for larger jitters because the response itself becomes undetectable. Expressed as a share of the observed loss of phase locking, the group test needed *θ* ≥0.15–0.16 in the children and *θ* ≥0.09 in the adults. Individual detection never exceeded 22% when jitter was added to the existing noise, and reached at most 51–75% when the whole observed loss was attributed to jitter. At 4 and 16 Hz the design was weaker: in the children, the maximum group power was 0.37–0.66, and in the adults 0.72–0.88. With *σ* = *θ* = 0, the group false-positive rate was 4.4–5.8% across all 48 curves (three frequencies, two blocks, two cohorts, two noise models and two families; nominal 5%).

**Figure 5.**
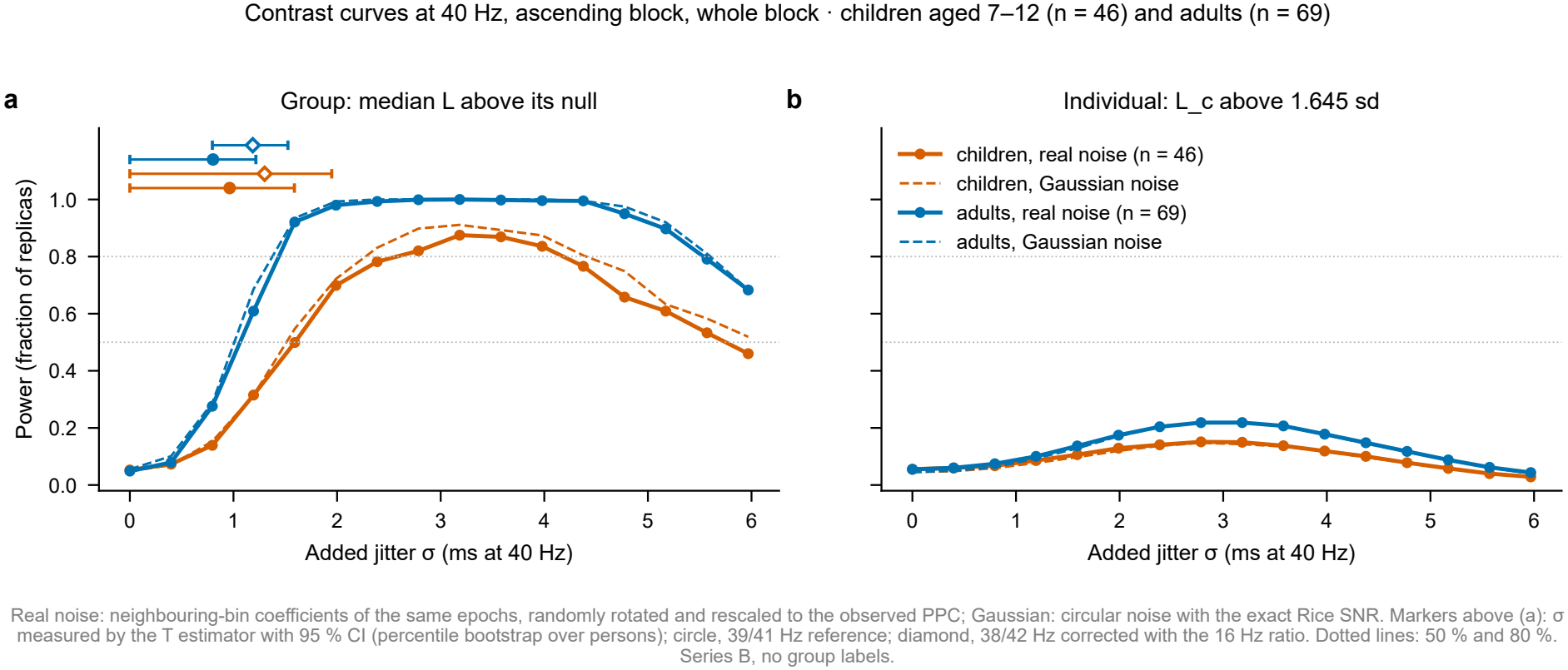
Contrast curves at 40 Hz (ascending block, whole block) for children (*n* = 46) and adults (*n* = 69). (a) Power of the group test (*L* above its null) and (b) fraction of persons detected individually, as a function of an added jitter, with real noise (neighbouring-bin coefficients of the same epochs, randomly rotated and rescaled to the observed PPC) and with circular Gaussian noise at the exact Rice SNR. Markers above panel (a): the jitter measured by estimator *T* on the whole block, with its 95% CI (circle, 39/41 Hz; diamond, 38/42 Hz corrected). Dotted lines: 50% and 80% power.

**Figure 6.**
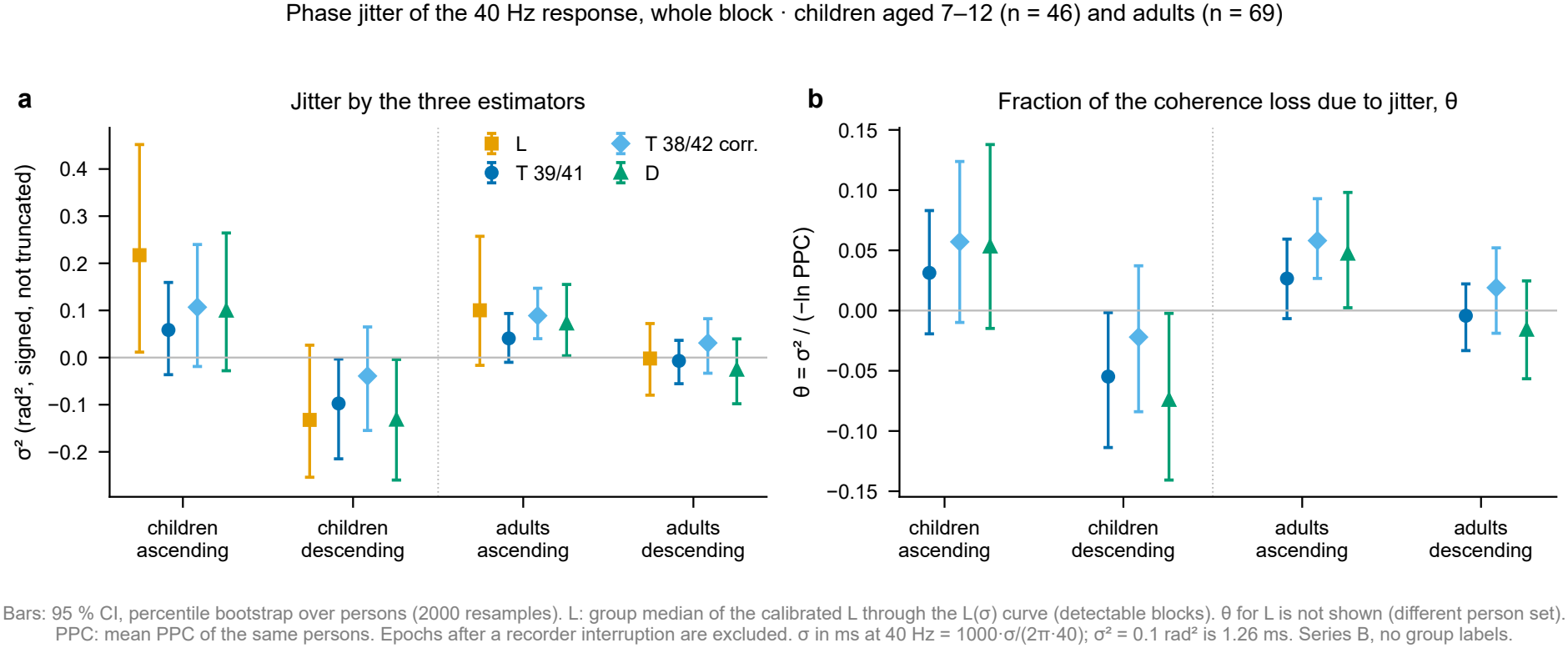
Phase jitter of the 40-Hz response, whole block (primary analysis), in children (*n* = 46) and adults (*n* = 69), ascending and descending blocks. (a) *σ*^2^, signed and not truncated, by estimators *L, T* (two noise references) and *D*. (b) The fraction of the coherence loss due to jitter, *θ*, by *T* and *D* (*L* is not shown because it uses only blocks with a detectable response, a different set of persons). Epochs after a recording interruption are excluded. Bars: 95% percentile bootstrap CIs over persons (2000 resamples). The same analysis restricted to 30–150 s is in Fig. 8.

### 3.5 Empirical demonstration

#### Phase locking

The 40-Hz response was the most phase-locked in both cohorts (median PPC, ascending and descending blocks: children 0.12 and 0.16; adults 0.21 and 0.18), and was detected by *T* ^2^ in 90–96% of blocks. At 4 and 16 Hz the median PPC was 0.03–0.08, and 69–84% of blocks were detected.

#### Detection of jitter by *L*

In the ascending 40-Hz block, the cloud of epoch coefficients was elongated tangentially in both cohorts: the group median of *L*_*c*_ was +0.084 in the children and +0.065 in the adults (*p* = 0.002 and 0.003 against the calibrated Gaussian null). Against a null that keeps the real magnitudes of each epoch, the excess remained outside the 95% band with the same persons (percentiles 99.0 and 98.5), but not when persons were also resampled (percentiles 94.9 and 93.9). The evidence for jitter is therefore consistent but not decisive against the most conservative null. In the descending block, *L*_*c*_ was −0.004 in the adults and −0.077 in the children, the latter below the band with the same persons and inside it with resampling. The epoch-to-epoch structure did not support a slow drift, which would make the autocorrelation of the epoch phases positive: it was not positive at lags of 1, 5 and 20 epochs. In the children, however, the lag-1 autocorrelation was negative, with an interval that excluded zero ( −0.048 [ −0.110; −0.026], 30–150 s), a departure from independent epochs. In the whole block, the processing alone (removal of the mean phase and of the drift) produces a lag-1 autocorrelation of about −0.01; against this expectation, simulated with the real templates, the children lay in the lower tail (percentiles 2.0–4.5, in both blocks) and the adults near the centre. A classification against simulated scenarios with the real templates favoured jitter over noise alone, a mixture or drift in both cohorts (30–150 s segment).

#### Magnitude of the jitter

Table 3 gives the primary estimates (whole block). In the ascending block, the jitter by *T* was 0.96–1.30 ms in the children and 0.80–1.19 ms in the adults, the range spanning the two noise references. In the children none of the confidence intervals of *T* or *D* excluded zero; in the adults, *T* with the corrected 38/42-Hz reference (1.19 [0.80; 1.53] ms) and *D* (1.07 [0.24; 1.57] ms) did. The jitter fraction was small: *θ* by *T* was 0.031–0.057 in the children and 0.027–0.058 in the adults. Jitter thus accounted for at most about 6% of the loss of phase locking (on the log scale); the rest was due to the noise factor. The radial and tangential excesses over the noise reference pointed to jitter rather than to amplitude variability: in the ascending block the excess was tangential (*e*_*t*_ − *e*_*r*_ = +0.045 [ −0.016; +0.105] in the children and +0.048 [+0.002; +0.094] in the adults, 39/41 Hz), with no radial excess. The measured jitter lies below the range that the contrast curves can detect reliably at group level, which is consistent with the borderline detection by *L*.

**Table 3:** Phase jitter of the 40-Hz response, whole block (primary analysis). *σ*^2^ is signed and not truncated; *σ* in ms is 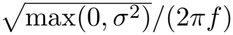. 95% percentile bootstrap CIs over persons (2000 resamples). *θ* is not given for *L*, which uses only blocks with a detectable response.

| Cohort, block | Estimator | *n* | *σ*<sup>2</sup> (rad<sup>2</sup>) | *σ* (ms) | *θ* |
|---|---|---|---|---|---|
| Children, ascending | *T*, 39/41 Hz | 46 | +0.059 [−0.036; +0.159] | 0.96 [0.00; 1.59] | +0.031 [−0.019; +0.083] |
|  | *T*, 38/42 Hz corr. | 46 | +0.107 [−0.019; +0.240] | 1.30 [0.00; 1.95] | +0.057 [−0.010; +0.124] |
|  | *D* | 46 | +0.100 [−0.028; +0.264] | 1.26 [0.00; 2.05] | +0.053 [−0.015; +0.138] |
|  | *L* | 43 | +0.217 [+0.012; +0.452] | 1.85 [0.43; 2.67] | — |
| Children, descending | *T*, 39/41 Hz | 46 | −0.097 [−0.215; −0.003] | 0.00 | −0.055 [−0.114; −0.002] |
|  | *T*, 38/42 Hz corr. | 46 | −0.039 [−0.155; +0.065] | 0.00 [0.00; 1.01] | −0.022 [−0.084; +0.037] |
|  | *D* | 46 | −0.132 [−0.260; −0.004] | 0.00 | −0.074 [−0.141; −0.002] |
|  | *L* | 44 | −0.132 [−0.254; +0.026] | 0.00 [0.00; 0.64] | — |
| Adults, ascending | *T*, 39/41 Hz | 69 | +0.041 [−0.010; +0.093] | 0.80 [0.00; 1.22] | +0.027 [−0.007; +0.059] |
|  | *T*, 38/42 Hz corr. | 69 | +0.089 [+0.040; +0.147] | 1.19 [0.80; 1.53] | +0.058 [+0.027; +0.093] |
|  | *D* | 69 | +0.072 [+0.004; +0.155] | 1.07 [0.24; 1.57] | +0.047 [+0.002; +0.098] |
|  | *L* | 62 | +0.100 [−0.016; +0.257] | 1.26 [0.00; 2.02] | — |
| Adults, descending | *T*, 39/41 Hz | 69 | −0.007 [−0.055; +0.036] | 0.00 [0.00; 0.76] | −0.004 [−0.033; +0.022] |
|  | *T*, 38/42 Hz corr. | 68 | +0.031 [−0.033; +0.082] | 0.70 [0.00; 1.14] | +0.019 [−0.019; +0.052] |
|  | *D* | 69 | −0.026 [−0.098; +0.040] | 0.00 [0.00; 0.79] | −0.016 [−0.057; +0.025] |
|  | *L* | 65 | −0.002 [−0.080; +0.072] | 0.00 [0.00; 1.07] | — |

#### Ascending against descending block, and children against adults

In the children, the jitter was larger in the ascending than in the descending block (paired difference in *σ*^2^: *T*, 39/41 Hz, +0.156 [+0.011; +0.317]; *D*, +0.231 [+0.047; +0.437]; *L*, +0.364 [+0.094; +0.649]; with *T* and the corrected 38/42-Hz reference the interval just included zero). In the adults the difference excluded zero only with *D* (+0.098 [+0.004; +0.211]). Because the block order was fixed, this difference cannot be attributed to a state rather than to order. The individual reliability of the jitter could not be established: the intraclass correlation of *L* between the two blocks was +0.16 [ −0.10; +0.41] in the children and −0.03 [ −0.27; +0.21] in the adults, against 0.82–0.84 for the PPC, but a low value is also expected when the individual *L* is dominated by estimation noise. No difference between children and adults was demonstrated: none of the confidence intervals of the difference excluded zero, in either block or with any estimator.

#### The descending block in the children

Here *σ*^2^ was negative, with the interval just below zero for *T* (39/41 Hz) and *D*; with the corrected 38/42-Hz reference, *T* was close to zero ( −0.039 [ −0.155; +0.065]). The radial excess exceeded the tangential one (*e*_*t*_−*e*_*r*_ =−0.071 [ −0.139; −0.003]). Because *D* uses no noise reference, its negative value cannot come from a reference that overestimates the noise: it means that Var *X >* Var *Y* . Amplitude variability without jitter would leave *T* near zero and give 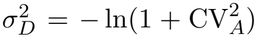. With the moments used here, *P* = *C* + *V*_*X*_ + *V*_*Y*_ holds exactly, and from it 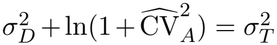, where 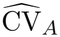 is the amplitude variability estimated by *T* (in this block 0.19 [0.00; 0.35] with the 39/41-Hz reference, and about 0.3 with the corrected 38/42-Hz reference). Whether amplitude variability alone explains *D* is therefore the same question as whether 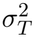 can be zero: it can with the corrected 38/42-Hz reference, whose interval includes zero, but not with 39/41 Hz, which gives a negative value that no model with *σ*^2^ ≥ 0 produces. The latter points to a 39/41-Hz reference that slightly overestimates the noise, by about 2–4%, as the radial excesses of about −2% in the ascending blocks and the narrow peak at 39.1 Hz also suggest (Table S1). Capping the epochs with the largest magnitudes (above the 99th percentile within each person) did not bring *D* closer to zero (−0.150), so its value is not driven by a few atypical epochs. Phase lapses would make *D* negative but *T* positive: 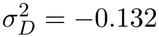 corresponds to a lapse fraction of about 0.13 and 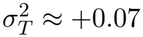, at the upper edge of the interval observed with the corrected reference, so they are only marginally compatible (Section 2.4; Table S1). Both projections had heavier tails than expected under Gaussian noise, as in other cohort-block cells that fit well; under circular noise, heavy tails widen the sampling distribution of *D* but cannot bias it. With a fixed spatial filter instead of the frontocentral average, the negative values shrank towards zero (*T* : −0.014 [−0.076; +0.042]; *D*: −0.066 [ −0.150; +0.013]); this is only suggestive, because the filter was not adopted for the primary analysis and its own noise axis was not random relative to the response (Table S1). We therefore read this block as compatible with amplitude variability without jitter, given a noise reference that is slightly too high at 39/41 Hz, and not as evidence about jitter.

#### Secondary analysis: 30–150 s

Restricting the estimates to 30–150 s of each block gave larger values in the ascending block (children: *T* 1.13–1.60 ms, *D* 1.67 ms; adults: *T* 1.07–1.29 ms, *D* 1.26 ms) and *θ* up to 0.09, and the children’s excess in *L* then exceeded even the most conservative null (percentile 99.2). This segment was chosen after an exploratory analysis had located the excess there, so these estimates may be inflated and we report them only as secondary. The difference between the first 30 s and the rest did not exceed its null band. The estimates are shown in Fig. 8.

#### Robustness

Undoing the rounding of epoch onsets restored the evoked power to 0.998 [0.994; 1.001] of its reference value (against 0.982 without the correction). The other checks listed in Section 2.7 did not change the conclusions, with two qualifications that concern the reading of the adults’ estimates. First, with four noise references for *T* (39/41, 38/42 and 37/38/42/43 Hz, and 38/42 Hz corrected for leakage; Fig. 7e), *σ*^2^ in the ascending block ranged from +0.022 to +0.107 rad^2^ (0.59–1.30 ms) in the children, with every interval including zero, and from +0.041 to +0.089 rad^2^ (0.80–1.19 ms) in the adults, whose interval excluded zero with three references but not with 39/41 Hz. Second, with a fixed spatial filter instead of the frontocentral average (39/41 Hz reference), *σ*^2^ by *T* barely changed (children +0.057, adults +0.033 rad^2^) and its interval still included zero in both cohorts, while *D* crossed the zero boundary in opposite directions, narrowly in both: its interval excluded zero in the children (+0.100 [+0.015; +0.209]) and included it in the adults (+0.049 [ −0.006; +0.105]). With this filter, however, the noise axis was not random relative to the response (Rayleigh *p* = 0.031), so these values are less reliable than those of the regional average. Whether a single interval excludes zero therefore depends on choices that are equally defensible; the magnitude, about 1 ms, does not.

**Figure 7.**
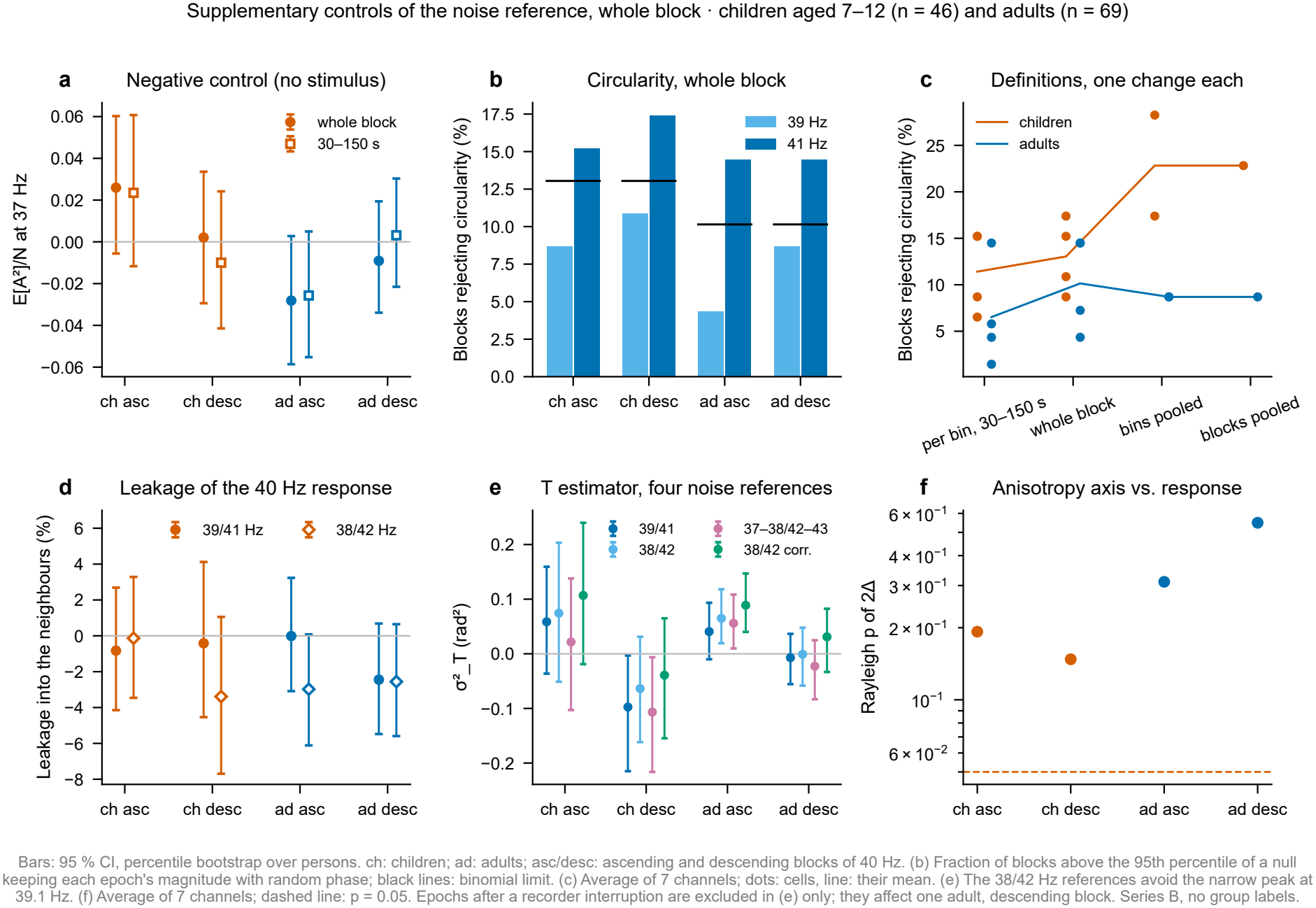
Controls of the noise reference, children and adults, ascending and descending 40-Hz blocks, whole block. (a) Negative control at 37 Hz, without stimulus, for the whole block and for 30–150 s. (b) Circularity of the noise in the neighbouring bins: fraction of blocks rejecting circularity (black lines, binomial limit). (c) Circularity under alternative definitions, each changing one choice (30–150 s, bins pooled, blocks pooled). (d) Leakage of the 40-Hz response into the neighbouring bins. (e) Estimator *T* with four noise references. (f) Axis of the anisotropy relative to the response, for the frontocentral average. Panel (e) excludes the epochs after a recording interruption; the other panels include them (one adult descending block). Bars: 95% percentile bootstrap CIs over persons.

**Figure 8.**
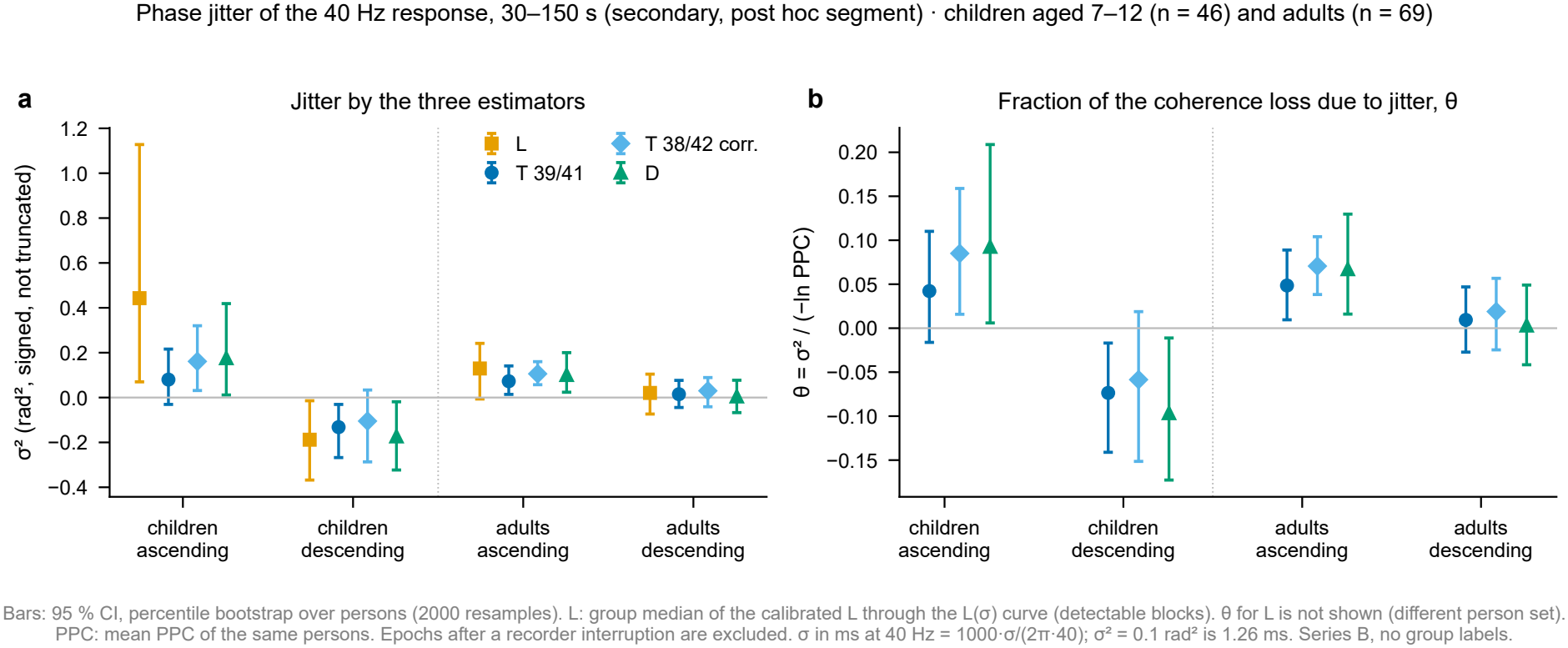
As Fig. 6, restricted to 30–150 s of each block. Secondary analysis: the segment was chosen after an exploratory analysis had located the tangential excess there, so these estimates may be inflated.

## 4 Discussion

### 4.1 Phase locking is a product, not a measure of timing

The main result is that, under circular noise independent of the jitter, phase locking factorizes exactly into a jitter factor and a noise factor (Eq. 4), so that its loss on a logarithmic scale splits into two additive terms (Eq. 5). Both ingredients were known: the phase distribution of a phasor in Gaussian noise (Rice, 1944) and the characteristic function of a circular distribution (Mardia and Jupp, 2000). What is new is their combination in closed form and its use to define *θ*, the fraction of the loss due to jitter, for any shape of the jitter distribution. Bharadwaj and Shinn-Cunningham (2014) showed by simulation that the measured PLV approaches the jitter-limited value only at high SNR; Eq. (4) is the exact version of that observation, and shows how far from that limit single-epoch EEG usually is. At the SNRs we measured (*k* ≈ 0.2–0.4), the noise factor alone is about 0.4–0.5.

The practical consequence is that a lower PLV in one group cannot be read as a loss of temporal precision unless the noise factor is controlled. Wolff et al. (2022) reported both a lower SNR and a lower inter-trial phase coherence in schizophrenia and, holding the noise fixed in simulation, attributed the reduction of phase coherence to phase offsets; under the factorization, part of that reduction follows from the lower SNR alone (*θ <* 1), so the inferred offset is an upper bound. The same applies to 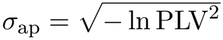, the jitter obtained by ignoring the noise, which corresponds to *θ* = 1. A related literature on “neural unreliability” measures inter-trial coherence, SNR and trial-to-trial variability of evoked responses as separate quantities. In Rett syndrome, a lower inter-trial phase coherence came with a lower SNR, and denoising by source separation removed the group difference in trial-to-trial variability, although not that in phase coherence (Brima et al., 2024); in autism and schizophrenia, a larger amplitude variability coexisted with an unchanged inter-trial coherence (Haigh et al., 2023); and Butler et al. (2017) cautioned that a lower SNR has many possible causes besides an unreliable response. The factorization provides the model that links these quantities: under circular noise, a lower SNR alone lowers phase coherence, and the geometry of the epoch coefficients separates amplitude from timing variability.

### 4.2 Three estimators with complementary weaknesses

The epoch coefficients carry more information than their phases, and the geometry of the cloud in axes fixed to the mean response separates the mechanisms: noise spreads it isotropically, jitter tangentially and amplitude variability radially. Descriptions of the cloud as an ellipse with free axes (Norouzpour et al., 2023) capture its shape but not this correspondence. No single estimator is free of assumptions. *T* is unaffected by amplitude variability but depends on the noise reference, and is inflated by an excess of noise in the signal bin; *D* needs no reference, and so answers the objection of Mast and Victor (1991) to neighbouring-bin references, but is biased downwards by amplitude variability; *L* has the most robust null but its conversion to *σ* depends on the shape and heterogeneity of the jitter. Their disagreement is therefore itself informative: when *T* exceeds *D*, either the amplitude varies or the signal bin carries excess noise, and the radial and tangential excesses tell the two apart. This is why we recommend detecting with *L*, measuring with *T*, and reporting *D* alongside. Two other families of approaches deserve mention. Latency-alignment methods for event-related potentials, from the adaptive (Woody) filter (Harris and Woody, 1969) to residue iteration decomposition (Ouyang et al., 2011), estimate the latency of each trial. At single-epoch SNRs of 0.2–0.4 such per-epoch estimates are unreliable, and alignment to a template tends to incorporate noise patterns that resemble it (Harris and Woody, 1969); the moment estimators need no per-epoch latency. A full likelihood or Bayesian fit of the generative model (the Rice distribution convolved with the jitter distribution) would be more efficient when the model is correct, but it depends on the shape of the jitter and of the noise, which the moments do not; the children’s descending block shows how an estimate that depends on a noise reference can fall outside the range the model allows. The phase-locking value studied here is the vector strength of the auditory literature (Goldberg and Brown, 1969). Inverting the phase locking, the usual alternative, is unbiased only with the exact noise factor and fixed amplitudes; with variable amplitudes it reads amplitude variability as jitter (Table 2).

### 4.3 What the data show

In both cohorts the 40-Hz response carried a small tangential excess, consistent with a jitter of about 1 ms. That jitter accounted for at most about 6% of the loss of phase locking; the rest was set by the noise factor. This small fraction is partly a property of the recordings: at an SNR of about 0.23, even a jitter of 3 ms would account for only about a quarter of the loss. The evidence for the jitter itself was borderline. *L* detected it against the Gaussian null and against the real-magnitude null with the same persons, but not when persons were also resampled; whether a single interval of *T* or *D* excluded zero depended on the noise reference and on the spatial combination of channels, choices that are equally defensible. The magnitude did not.

This is what the contrast curves predict. At the SNR of these recordings, the group test reached a power of 0.8 only for jitters above about 2.3 ms in the children and 1.4 ms in the adults, and the measured jitter lies below that window. The design would have detected a jitter of 2–4 ms reliably, and larger jitters are bounded by the observed phase locking itself (*σ*_ap_), but it cannot settle whether a jitter of about 1 ms is present. We consider this the most useful outcome of the empirical demonstration: it shows how the framework turns a borderline result into a statement about what the paradigm can and cannot resolve, instead of a null result of unknown sensitivity.

The secondary analysis of 30–150 s gave larger estimates, and the children’s excess in *L* then exceeded even the most conservative null. That segment was chosen after an exploratory analysis had located the excess there, so its estimates are likely to be inflated, and we do not base any conclusion on it. The difference between the ascending and descending blocks in the children cannot be attributed to a state, because the block order was fixed. The negative *σ*^2^ of the children’s descending block is compatible with amplitude variability without jitter, provided the 39/41-Hz reference slightly overestimates the noise, as other evidence suggests; phase lapses are only marginally compatible with *T* . No difference between children and adults was demonstrated; given the contrast curves, a difference of the size of the estimates themselves could not have been detected either.

### 4.4 Recommendations

For studies that compare phase locking between groups or conditions, the framework suggests four practices. First, report the per-epoch SNR, from the exact Rice relation (Eq. 3) rather than from the ratio or Gaussian approximations, which fail at the SNRs typical of single-epoch EEG. Second, decompose any difference in phase locking into its jitter and noise terms and report the fraction due to jitter, *θ*_Δ_, rather than *θ* alone, which also depends on the SNR. Third, when the question is about timing, estimate the jitter directly from the epoch coefficients, with more than one estimator. Fourth, compute contrast curves on the dataset’s own templates before interpreting a null or borderline result. The `ssrjitter` package implements all four.

### 4.5 Limitations

The theory assumes that the noise is circular and independent of the jitter, and that epochs are independent and identically distributed. The model also treats the response as added to background activity that is independent of it. If the stimulus instead resets the phase of ongoing activity at the stimulation frequency (entrainment), part of what is counted as noise is locked to the stimulus and this assumption fails. Whether the 40-Hz response is a superposition of transient responses (Galambos et al., 1981) or an entrained oscillation is an open question that these estimators do not settle. The factorization needs only circular noise, but the closed form of the noise factor assumes Gaussian noise, and the epoch coefficients had heavier tails than Gaussian noise in several cohort-block cells; the moment estimators *T* and *D* do not depend on Gaussianity, but the Gaussian null of *L* and the Rice noise factor do, which is one reason for the real-magnitude nulls. Heavy-tailed noise of the same power degrades phase locking less than Gaussian noise: for a scale mixture of Gaussians the low-SNR noise factor grows by about 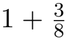 Var(*s*), where E |*N*| ^4^*/*(E |*N*| ^2^)^2^ = 2(1 + Var *s*). In the neighbouring bins this ratio was 2.16–2.42 across the four cohort-block cells (about 2 under Gaussian noise with the same number of epochs), so Var(*s*) ≈ 0.09–0.22; in simulation, such a scale mixture raises the noise factor by 2–7% and lowers the noise term −2 ln PLV_R_ by 0.05–0.13 at the SNRs of our data. The SNR obtained by inverting the Gaussian Rice relation may therefore be overestimated by roughly 5–17%. The ratio cannot distinguish epoch-to-epoch fluctuations of the noise power from slow changes within a block. This affects the estimated SNR (Fig. 2), the inversions of Table 2 and the Gaussian contrast curves, but not *T, D, θ* (which uses the observed PPC) or the contrast curves with real noise. The estimators describe epoch-to-epoch jitter at the scale of the epoch length; jitter within epochs is absorbed into the amplitude and partly into the noise reference. *T* and *D* equal the circular variance that defines *θ* only when 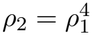, and can depart from it for multimodal jitter or lapses. Circularity was rejected at 41 Hz in more blocks than expected (Fig. 7b), although the axis of the anisotropy was random relative to the response, so it adds dispersion rather than bias. The noise reference of *T* comes from neighbouring bins; we addressed its main weakness with *D* and with four references, but an excess of noise confined to the signal bin cannot be excluded. In the children this matters: under circularity of the noise, which was not rejected for the axis of the anisotropy, the upper limit of the radial excess (*e*_*r*_ ≤ 0.024) bounds the excess in the signal bin and allows a bias of *T* of up to about 0.05 rad^2^ (*δ/*2*k*), nearly the whole estimate, whereas in the adults it stays below about 0.016 rad^2^; this is why *D* is reported alongside *T* . The group estimand of *T* is an SNR-weighted jitter, which equals the common jitter only when all persons share it. The empirical demonstration used one dataset, one region of seven channels with template electrode positions, a fixed block order and an uncalibrated sound level; it pooled typical readers and readers with dyslexia, and makes no claim about either group. Finally, the individual reliability of the jitter could not be established: at these SNRs the individual estimates are dominated by estimation noise, and a per-person measure of temporal precision would need longer recordings or a higher SNR, for example through spatial filtering.

### 4.6 Conclusion

Phase locking confounds the temporal precision of a response with its signal-to-noise ratio. The exact factorization separates the two, the jitter fraction *θ* says how much of a given loss is due to timing, and three estimators with complementary weaknesses measure the jitter from the epoch coefficients. In auditory steady-state responses at 40 Hz, children and adults alike, the loss of phase locking was almost entirely due to noise, and any jitter was of about 1 ms, below what the paradigm can resolve.

## Ethics

Series B was recorded within the objectives of a protocol approved by the Ethics Committee of the University of Málaga (CEUMA, 16-2020-H), in accordance with the Declaration of Helsinki. Written informed consent was obtained from the adult participants and from the parents or legal guardians of the children.

## Acknowledgements

This work was carried out in the Leeduca research group at the University of Málaga, led by Juan Luis Luque, which recorded the data. I thank Juan Luis Luque and Amanda Flores for access to the dataset and for their help with the details of the recording.

## Use of AI tools

Claude (Anthropic) was used as a research assistant throughout this work: to search the literature, to develop and check derivations, to propose analyses and robustness checks, and to draft and edit the text. Claude Code (Anthropic) wrote, tested and ran the analysis code under the author’s direction. The author defined the questions and the study, made all analytical decisions, reviewed and verified all code, derivations, results and text, checked every reference against its source, and takes full responsibility for the content.

## Supplementary material

**Table S1:**
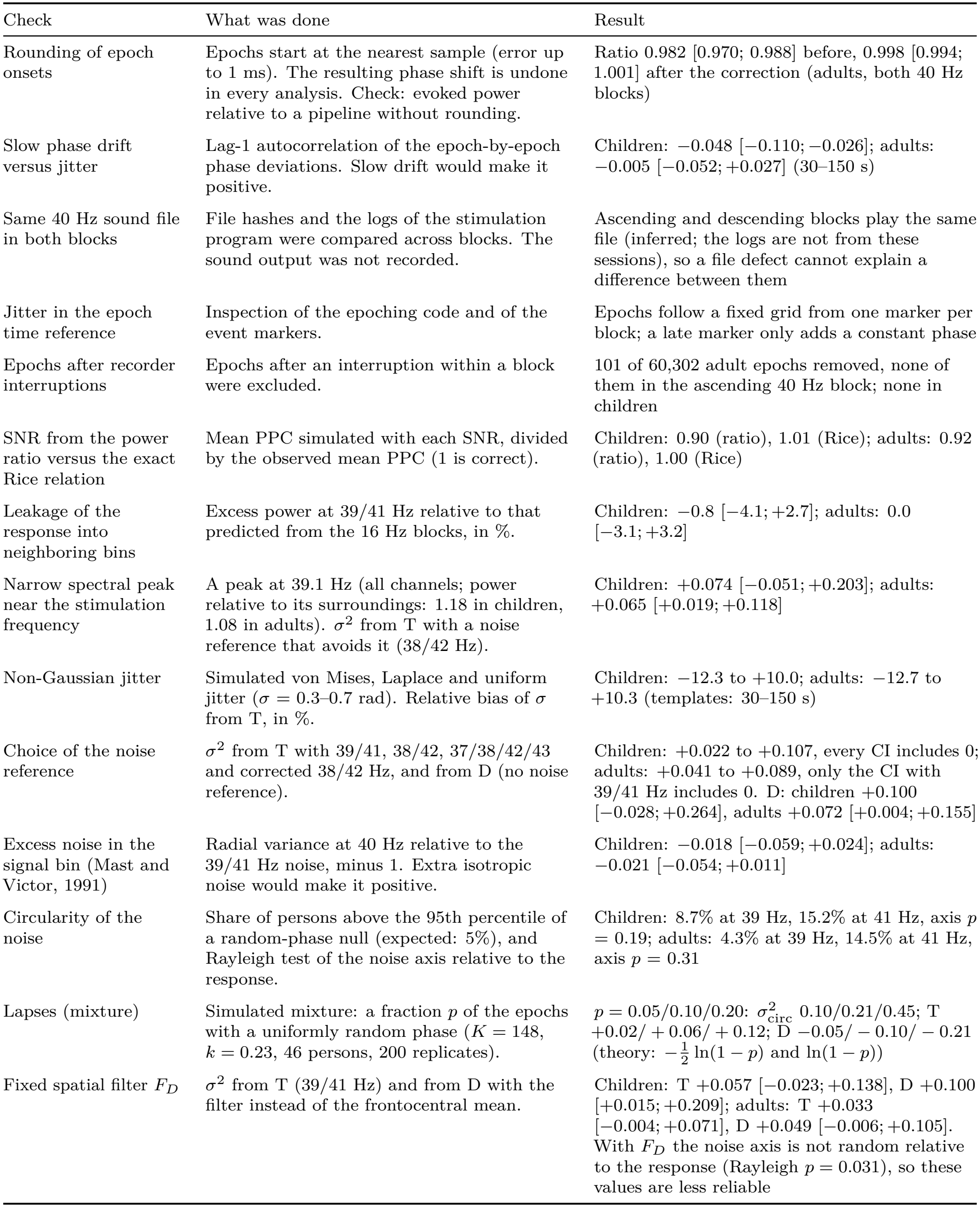
Robustness checks. Unless stated otherwise, values are for the whole ascending 40 Hz block (46 children, 69 adults), *σ*^2^ is the jitter variance in rad^2^, and brackets are 95% confidence intervals (percentile bootstrap over persons). T and D are the two jitter estimators. Rows marked 30–150 s were computed only in that window.

| Check | What was done | Result |
|---|---|---|
| Rounding of epoch onsets | Epochs start at the nearest sample (error up to 1 ms). The resulting phase shift is undone in every analysis. Check: evoked power relative to a pipeline without rounding. | Ratio 0.982 [0.970; 0.988] before, 0.998 [0.994; 1.001] after the correction (adults, both 40 Hz blocks) |
| Slow phase drift versus jitter | Lag-1 autocorrelation of the epoch-by-epoch phase deviations. Slow drift would make it positive. | Children: −0.048 [−0.110; −0.026]; adults: −0.005 [−0.052; +0.027] (30–150 s) |
| Same 40 Hz sound file in both blocks | File hashes and the logs of the stimulation program were compared across blocks. The sound output was not recorded. | Ascending and descending blocks play the same file (inferred; the logs are not from these sessions), so a file defect cannot explain a difference between them |
| Jitter in the epoch time reference | Inspection of the epoching code and of the event markers. | Epochs follow a fixed grid from one marker per block; a late marker only adds a constant phase |
| Epochs after recorder interruptions | Epochs after an interruption within a block were excluded. | 101 of 60,302 adult epochs removed, none of them in the ascending 40 Hz block; none in children |
| SNR from the power ratio versus the exact Rice relation | Mean PPC simulated with each SNR, divided by the observed mean PPC (1 is correct). | Children: 0.90 (ratio), 1.01 (Rice); adults: 0.92 (ratio), 1.00 (Rice) |
| Leakage of the response into neighboring bins | Excess power at 39/41 Hz relative to that predicted from the 16 Hz blocks, in %. | Children: −0.8 [−4.1; +2.7]; adults: 0.0 [−3.1; +3.2] |
| Narrow spectral peak near the stimulation frequency | A peak at 39.1 Hz (all channels; power relative to its surroundings: 1.18 in children, 1.08 in adults). *σ*<sup>2</sup> from T with a noise reference that avoids it (38/42 Hz). | Children: +0.074 [−0.051; +0.203]; adults: +0.065 [+0.019; +0.118] |
| Non-Gaussian jitter | Simulated von Mises, Laplace and uniform jitter (*σ* = 0.3–0.7 rad). Relative bias of *σ* from T, in %. | Children: −12.3 to +10.0; adults: −12.7 to +10.3 (templates: 30–150 s) |
| Choice of the noise reference | *σ*<sup>2</sup> from T with 39/41, 38/42, 37/38/42/43 and corrected 38/42 Hz, and from D (no noise reference). | Children: +0.022 to +0.107, every CI includes 0; adults: +0.041 to +0.089, only the CI with 39/41 Hz includes 0. D: children +0.100 [−0.028; +0.264], adults +0.072 [+0.004; +0.155] |
| Excess noise in the signal bin (Mast and Victor, 1991) | Radial variance at 40 Hz relative to the 39/41 Hz noise, minus 1. Extra isotropic noise would make it positive. | Children: −0.018 [−0.059; +0.024]; adults: −0.021 [−0.054; +0.011] |
| Circularity of the noise | Share of persons above the 95th percentile of a random-phase null (expected: 5%), and Rayleigh test of the noise axis relative to the response. | Children: 8.7% at 39 Hz, 15.2% at 41 Hz, axis *p* = 0.19; adults: 4.3% at 39 Hz, 14.5% at 41 Hz, axis *p* = 0.31 |
| Lapses (mixture) | Simulated mixture: a fraction *p* of the epochs with a uniformly random phase (*K* = 148, *k* = 0.23, 46 persons, 200 replicates). | *p* = 0.05/0.10/0.20: *σ*<sup>2</sup><sub>circ</sub> 0.10/0.21/0.45; T +0.02/ + 0.06/ + 0.12; D −0.05/ − 0.10/ − 0.21 (theory: $-\frac{1}{2}\ln(1-p)$ and ln(1 − *p*)) |
| Fixed spatial filter *F*<sub>*D*</sub> | *σ*<sup>2</sup> from T (39/41 Hz) and from D with the filter instead of the frontocentral mean. | Children: T +0.057 [−0.023; +0.138], D +0.100 [+0.015; +0.209]; adults: T +0.033 [−0.004; +0.071], D +0.049 [−0.006; +0.105]. With *F*<sub>*D*</sub> the noise axis is not random relative to the response (Rayleigh *p* = 0.031), so these values are less reliable |

